# Decision signals are evenly distributed across movement-tuned neuronal clusters in secondary motor cortex

**DOI:** 10.64898/2026.12.11.773121

**Authors:** Chaoqun Yin, João Couto, Anup Khanal, Michael B. Ryan, Marvin Vasquez, Jiarui Fang, Anne K. Churchland

## Abstract

Movements strongly shape cortical activity during decision-making, but what form these movement signals take, and how they are organized relative to decision signals in the same neurons, remain unclear. We recorded from the secondary motor cortex (M2) with Neuropixels probes while freely moving rats performed a multisensory decision task, and used unsupervised segmentation to divide their movements into sub-second “syllables”. Expert behavior was highly stereotyped: the 20 most frequent syllables accounted for about 90% of movements. M2 neurons fell into distinct categories according to their syllable tuning. By contrast, we found no evidence that the same neurons formed categories in their responses to task conditions (choice, stimulus modality). Although some syllables were closely tied to reporting the choice, during decision formation the upcoming choice could be decoded nearly as well from neurons tuned to those syllables as from neurons tuned to other syllables. Thus, within a single cortical population, movement signals are organized into categories, whereas decision signals are broadly distributed and depend only weakly on a neuron’s movement tuning.

**Highlights:**

1. Expert rats show stereotyped movement syllables during task performance.
2. In the secondary motor cortex, movement syllables are encoded in a categorical manner, but task-conditional activity during decision formation is category-free.
3. Syllable encoding is only weakly informative about the encoding of upcoming decisions.

## Introduction

Decision-making engages neurons that are also strongly modulated by movements^1–6^, yet it is unclear how decision and movement signals within individual neurons are related. In rodents, both decision-making and movement planning rely on the secondary motor cortex (M2, sometimes referred to by other names, e.g. frontal orienting field (FOF) or medial agranular cortex (AGm)^7–11^). M2 is critical for performing a wide range of cognitive tasks^7,10–15^, particularly during perceptual decision-making^15–20^. Inactivating M2 significantly impairs animals’ ability to make perceptual decisions^17–20^. M2 also encodes movement- and posture-related signals^21–24^ Loss of M2 function induces motor deficits, especially when movements require flexible adjustment^22,25^.

The dual role of rodent M2 in cognition and motor control, raises two questions about how movement and decision signals coexist. Do the two kinds of signal share the same population-level geometry (e.g., with neurons falling into categories) or do they differ? Second, does an individual neuron’s movement selectivity predict the decision signals it encodes? Most studies of M2 thus far have focussed either on exclusively movement signals^21–25^ or exclusively cognitive signals^11,13–16,19,20^, so these questions remain unanswered.

To address this gap, we measured neural activity in M2 as freely moving rats made perceptual decisions on a well-established multisensory decision-making task^26–28^. Rats were trained to make a left or right decision based on the repetition rate of a fluctuating pulse train (1 sec). We tracked the rats’ movements, then identified discrete movement modules (‘syllables’) in an unsupervised manner. Our analyses revealed that rat movements are composed of a number of sub-second syllables which are visually meaningful and highly stereotyped. Surprisingly, M2 neurons exhibit categorical representations of these syllables, with distinct neuronal clusters, each modulated by a small set of syllables. In contrast to the categorical encoding of syllables, the same neurons represent task variables (stimulus modality and upcoming decision) in a category-free way, indicating distinct neural geometries of movement and task signals.

Interestingly, although movements and decision signals often jointly modulate neurons, the two signals only weakly relate to each other: for instance, neurons that are selective for decision-correlated syllables do not preferentially encode upcoming decisions until almost the onset of decision execution. Instead, decision signals are broadly distributed across M2 neurons, largely independent of movement syllable selectivity. Overall, our work uncovered key principles of movement and decision encoding in M2, providing a foundation for future experimental and theoretical studies of how multiple signals are coordinated within a single cortical circuit.

## Results

### Neural activity of rat M2 correlates with upcoming decisions during perceptual decision-making

We trained six freely moving rats to perform a multisensory decision-making task that is similar to previous reports^26–28^. Water-restricted rats initiated each trial by nose-poking the central port, after which visual flashes, auditory clicks, or both were presented during a 1-s stimulus window. After an auditory go-cue, rats reported whether the total number of stimuli was greater or fewer than 12 by choosing the right or left port respectively (except for one rat trained on the opposite stimulus-response contingency). The sensory modality and stimulus number (7-17 events) changed randomly across trials. Correct decisions were rewarded with water, while incorrect decisions were punished by a 2-s sharp tone. Premature withdrawal from the center port before the go cue triggered a 2-s white noise. In 10% of trials, exactly 12 stimuli were presented (so that the rate was at the category boundary and supported neither choice), and the rewarded side was randomly assigned to the left or right port (Figure 1A; Methods).

**Figure 1:**
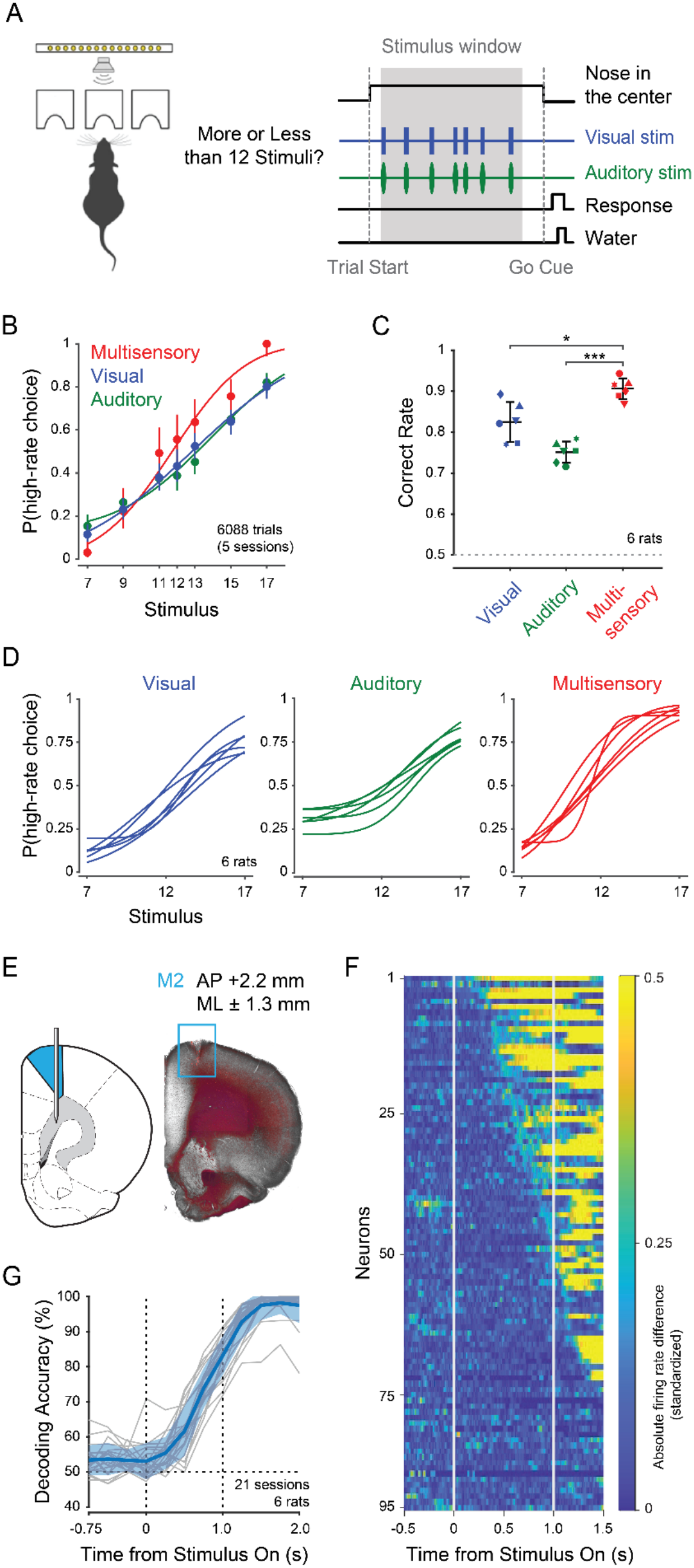
The neuronal activity of M2 shows strong choice selectivity. **A)** Rats were trained to make decisions based on the visual and/or auditory stimuli played during a 1s window. **B)** Example psychometric curves of an expert rat, fitted with cumulative normal functions. Error bars denote Wilson binomial confidence intervals. **C)** The correct rates in 3 stimulus modalities. Different shapes denote individual rats. Only the trials with 7 or 17 stimuli were selected. (Visual correct rate = 0.825 (mean) ± 0.049 (standard deviation), auditory = 0.751 ± 0.026, multisensory = 0.906 ± 0.025. p (visual-multisensory, paired t-test) = 0.015, p (auditory-multisensory, paired t-test) < 0.001) **D)** The psychometric curves of all 6 expert rats used in the following analyses (the curves for the rat trained on the flipped task were mirrored to align with other animals). **E)** One Neuropixels probe was chronically implanted in M2. **F)** The absolute firing rate differences between left- and right-choice trials (after z-score). The firing rates were averaged using a 50 ms sliding window with a 5 ms step size. 95 single neurons from one example session. The neurons were sorted based on their choice selectivity. **G)** The decision decoding accuracy of logistic regression. Thin grey lines: individual sessions. The blue line: the mean accuracy across 21 sessions. The shade denotes standard deviations. The decoding window was 250 ms long, with no overlap. The number of left- and right-choice trials were balanced before training. The regression model was 5-fold cross-validated.

In trained animals, the proportion of high-rate choices increased consistently as the stimulus rate increased (Figure 1B). As expected, we observed multisensory enhancement^26,28,29^, with multisensory trials exhibiting a higher correct rate than unisensory trials (Figure 1C). All six rats learned the association between stimulus rate and the correct side across all three sensory modalities (Figure 1D). Animals made decisions primarily based on stimulus information, though other factors such as choice history also affected upcoming decisions at a limited level (logistic regression, Supp. Fig. 1A).

In expert rats, we performed unilateral chronic Neuropixels 1.0 implantations to measure electrophysiological responses in M2 (Figure 1E; Methods)^30^. Single neurons with a firing rate of at least 0.5 spikes/s were included in the analyses. Consistent with previous studies^16,17,19^, the activity of M2 neurons showed strong selectivity for upcoming decisions. The firing rates of neurons began to differ for left versus right choices hundreds of milliseconds before the end of the stimulus window (Figure 1F; the firing rates of three example neurons are shown in Supp. Fig. 1B). Based on the firing rates, upcoming decisions could be decoded with high accuracy using logistic regression (Figure 1G; Methods).

### Movement during task performance can be divided into discrete syllables

We recorded behavioral videos during the task using an 80-Hz ceiling camera with a 640 × 512 resolution. All videos were recorded in the same rig to ensure the consistency of movement tracking. The movement of 19 body parts were tracked with DeepLabCut (Figure 2A; Supp. Video 1)^31^. The trajectories of 15 body parts (excluding 4 tail labels because of sporadically unstable tracking) were next analyzed with Keypoint-MoSeq, which identified sub-second movement syllables from continuous trajectories in an unsupervised manner (Methods)^32^. The syllables were extracted after aligning the animal to its anterior-posterior axis, ensuring that the syllables were determined only based on pose changes independent of body position or the direction of the animal.

**Figure 2:**
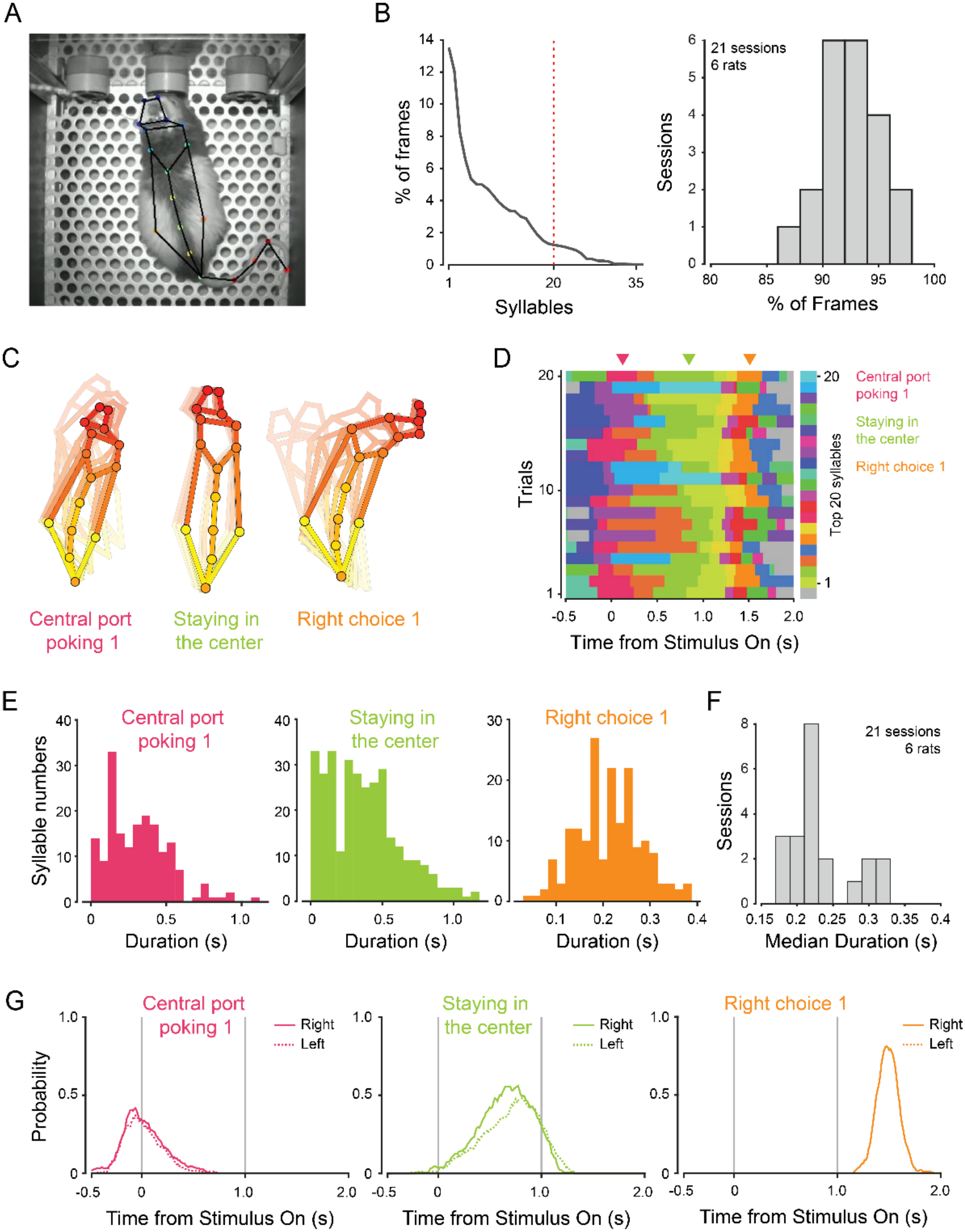
Rat movement during task performance are composed of discrete and meaningful syllables. **A)** The movement of 19 body parts were tracked with DeepLabCut. **B)** The 20 most frequent syllables accounted for approximately 90% of all frames. **Left panel:** percentage of frames accounted for by individual syllables in one example session. 93.31% of frames belonged to the 20 most frequent syllables. Syllables were sorted by the number of frames they occupied. **Right panel:** percentage of frames accounted for by the top 20 syllables across 21 sessions from 6 rats. **C)** 3 example syllables aligned according to the anterior-posterior axis. **D)** The syllable dynamics of 20 randomly selected example trials. The syllables within the window from −0.5 s to 2.0 s relative to stimulus onset are shown. The 3 triangles highlight the color bars of the 3 example syllables. Grey bars denote the frames not belonging to the top 20 syllables. Same example session as in panel B. **E)** The duration distribution of the 3 example syllables. Same example session as in panel B. **F)** Distribution of the session-wise median duration of the top 20 syllables across 21 sessions from 6 rats. **G)** Probability of example syllables over time. Solid lines denote right-choice trials, and dashed lines denote left-choice trials. In the “Right choice 1” panel, the dashed line is flat. The probability is calculated based on the same example session as in panel B.

Movements were highly stereotyped. Our analysis uncovered tens of movement syllables; the top 20 most frequent syllables accounted for about 90% of the frames within the window from −0.5 s to 2.0 s relative to stimulus onset (Figure 2B). These top 20 syllables were interpretable. For instance, syllable “central port poking 1” corresponded to the rat poking its nose into the central port to initiate a new trial. We similarly identified syllables “staying in the center”, “right choice 1”, and others (Figure 2C; Supp. Video 2-4). Overall, the order of syllables reflected the task structure, but there was also substantial variability in the timing and duration of syllables, addressing the concern that syllables were tightly aligned to task events and thus were merely task epochs under different names (Figure 2D, E; Supp. Fig. 2). The session-wise median durations of all syllables fell in the range from 170 ms to 350 ms (Figure 2F).

The probability of syllable occurrence further showed how animal movements transitioned between syllables as trials unfolded. For instance, syllables “central port poking 1” and “staying in the center” were not perfectly aligned to stimulus onset. Instead, the probability of their occurrence changed gradually, highlighting the variability in movement even when the task structure was fixed. On the other hand, syllable “right choice 1” was better temporarily aligned and peaked rapidly after the end of the stimulus window in right-choice trials, reflecting that movements related to choice reporting are less variable (Figure 2G; all top 20 syllables of the example session in Supp. Fig. 3). Finally, before rats left to report such choices, the syllable probabilities were influenced by upcoming decisions (e.g., in Figure 2G, the probability of syllable “staying in the center” differed between left- and right-choice trials during the stimulus window; also see syllable 2, 6, 11 in Supp. Fig. 3), aligning with previous studies showing that uninstructed spontaneous movements in well-trained animals contained task information^5,33–35^.

**Figure 3:**
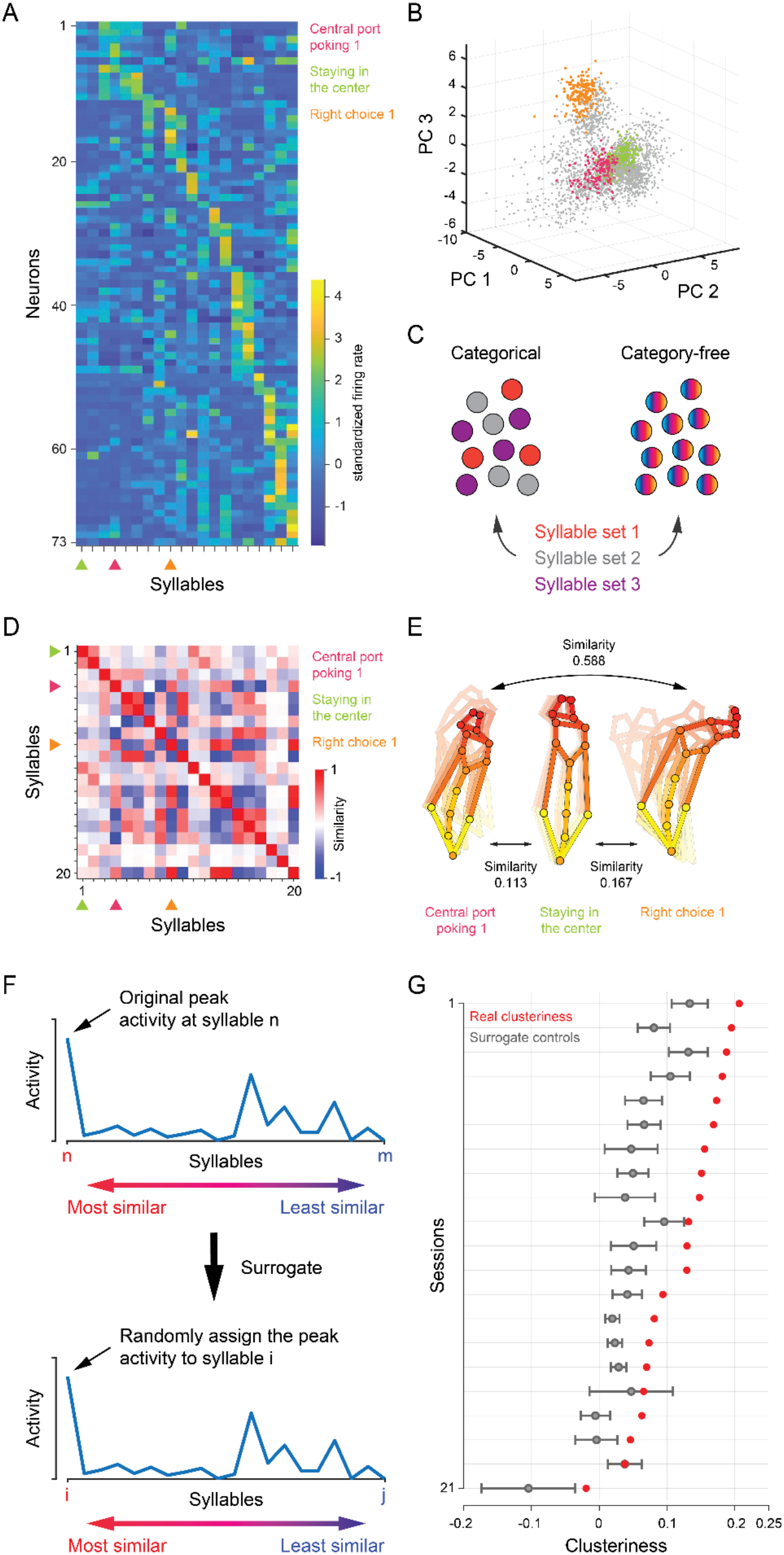
The neuronal representation of syllables in M2 is categorical. (Same example session as in figure 2B) **A)** The standardized firing rates of neurons in top 20 syllables (z-score). The neurons were sorted based on their syllable-specific firing rates in half of the trials, and plotted with the other half. The 3 triangles at the bottom of the panel indicate the 3 example syllables in figure 2C. **B)** Syllables in the PCA space of M2 activity. Each dot denotes an individual syllable event. The 3 example syllables in figure 2C are colored accordingly. Grey dots denote other syllables. The original dimensionality equals the number of M2 neurons. We show the population activity projected onto the top 3 principal components. **C)** Diagram of categorical and category-free encoding. Each circle denotes one neuron. In the “categorical” scenario, 3 neuron clusters encode 3 syllable sets respectively. In the “category-free” scenario, no cluster exists; every neuron contributes to the encoding of all syllables. **D)** Pairwise kinematic similarity among the top 20 syllables of the example session. **E)** Kinematic similarity between the 3 example syllables. **F)** In each surrogate, separately for each neuron, the syllable with the peak activity (syllable *n*) is identified first. Remaining syllables and corresponding activities are ranked based on their kinematic similarity to syllable *n (top)*. Next, the peak activity is randomly assigned to a different syllable *i*. Remaining syllables are then ranked by their similarity to syllable *i (bottom)*. The neural responses ranked in the original order based on syllable *n* are then assigned to this new syllable rank. The surrogate is next used as the input of ePAIRS. **G)** The real clusteriness values and their surrogate controls of all 21 sessions. Grey error bars denote the standard deviations of 200 surrogates. 16 out of 21 sessions show significant categorical encoding (real clusteriness > surrogate controls, p < 0.05). The real clusteriness values are significantly higher than the averaged clusteriness of surrogate controls (linear mixed-effects models with rat identity as a random effect, p < 0.001).

### M2 neurons show categorical encoding of movement syllables

We next analyzed the responses of M2 neurons during the top 20 syllables. Given the relatively short, variable syllable durations, we calculated the mean firing rate of each neuron in each syllable that was at least 100 ms long. For each syllable type, we randomly divided all syllable events into two groups. The mean responses of M2 neurons were sorted according to their peaks in one group, and plotted using the other group. Individual M2 neurons were typically modulated by a small subset of syllables (Figure 3A). At the population level, principal component analysis (PCA) showed that different syllables occupy distinct neural spaces (Figure 3B).

To understand the representational geometry of M2 neurons, we applied elliptic projection angle index of response similarity (ePAIRS) analysis to our data^28,36^. The goal of ePAIRS is to test whether M2 encodes syllables with neuron clusters representing distinct sets of syllables (“categorical”), or with syllable representations varying smoothly across neurons (“category-free”) (Figure 3C).

Our test, ePAIRS, transfers the differences in neuronal responses during syllables into angles between vectors, with each vector denoting a neuron. Neurons with similar response properties have small angles between their vectors. Categories would be detected by the smaller-than-random angles between neurons in the same category. ePAIRS generates a clusteriness value, which ranges from -1 to 1. A value of −1 indicates that neuron vectors are uniformly distributed, reflecting no categorical encoding. A value of 1 indicates that neurons within each category have identical response vectors (zero angle), representing perfect categorical encoding. A value of 0 indicates a level of categorical encoding indistinguishable from that of randomly shuffled data (Methods).

Unlike previous studies that applied category analyses to discrete task conditions by design, movement syllables are extracted from continuous kinematic measures. One concern is that grouping continuous movements into discrete syllables and averaging the neuronal activity within each group may give the appearance categories, even if movement encoding is uniform across neurons and thus category-free (Supp. Fig. 4A, B). To account for this confounding effect, we compared real neurons to shape-preserving “surrogate” neurons based on the kinematic similarity between syllables. We first calculated a metric of pairwise kinematic similarity among syllables, which spans from -1 to 1 (Figure 3D,E; Methods). A value of 1 means that two syllables have exactly the same movement, and -1 means that two syllables are the same in terms of the movement amplitude, but in opposite directions.

**Figure 4:**
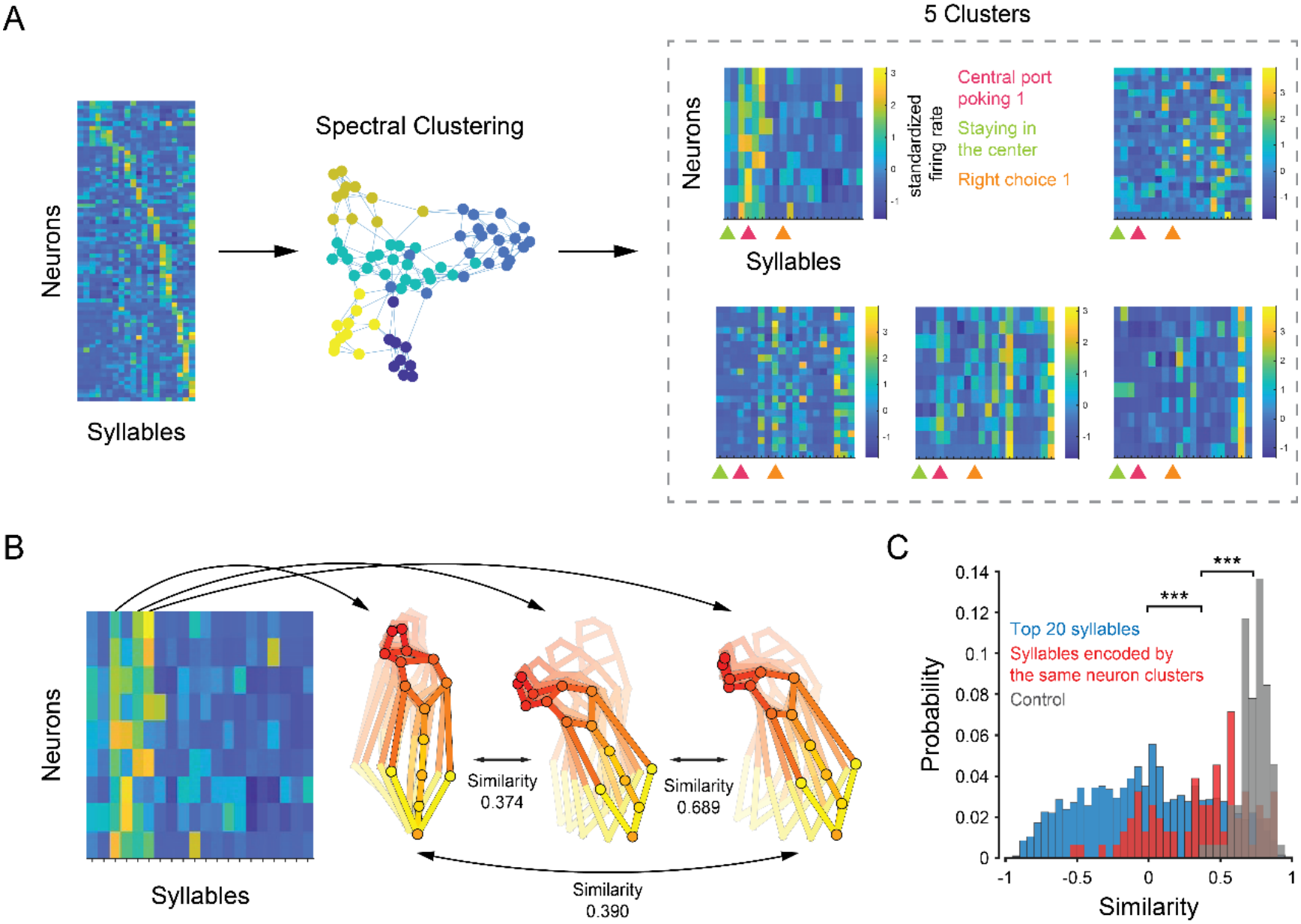
Syllables encoded by the same M2 neuron cluster are distinct yet more similar than expected by chance. (Same example session as in figure 2B) **A)** Method for clustering and 5 example clusters we identified. The 3 triangles indicate the 3 example syllables in figure 2C. **B)** The upper-left cluster in panel A encodes 3 leftward posture-adjusting syllables. The pairwise similarities between these 3 syllables are 0.374, 0.689, and 0.390. **C)** The distributions of pairwise syllable similarity. **Blue distribution:** the similarities among all top 20 syllables, -0.0082 (mean) ± 0.4457 (standard deviation). **Red distribution:** the similarities among the syllables encoded by the same neuron clusters, 0.3665 ± 0.3494. **Grey distribution:** similarities among the encoded syllables and their most similar neighbor syllables, 0.7308 ± 0.1040. These 3 distributions are significantly different from each other (p (unpaired t-test) < 0.001). Data from 6 rats. Keypoint-MoSeq models were trained separately for each rat.

To construct each shape-preserving surrogate, we identified each neuron’s preferred syllable as the syllable eliciting its highest mean activity and independently selected a new preferred syllable at random. We ordered each neuron’s activity according to the kinematic similarity of their associated syllables to its original preferred syllable, then reassigned those responses to syllables ordered by similarity to the new preferred syllable (Figure 3F; Methods). In this way, our test preserved the cross-syllable structure between neuronal activity and syllable similarity while randomizing the syllable encoding. This surrogate test was run 200 times for each session, we therefore got a control distribution with 200 surrogate clusteriness values, enabling us to compare the real clusteriness to this control distribution (Supp. Fig. 4C). This approach addressed the false positive issue induced by grouping continuous movement into discrete syllables. One example surrogate for an example neuron is demonstrated in Supp. Fig. 5.

**Figure 5:**
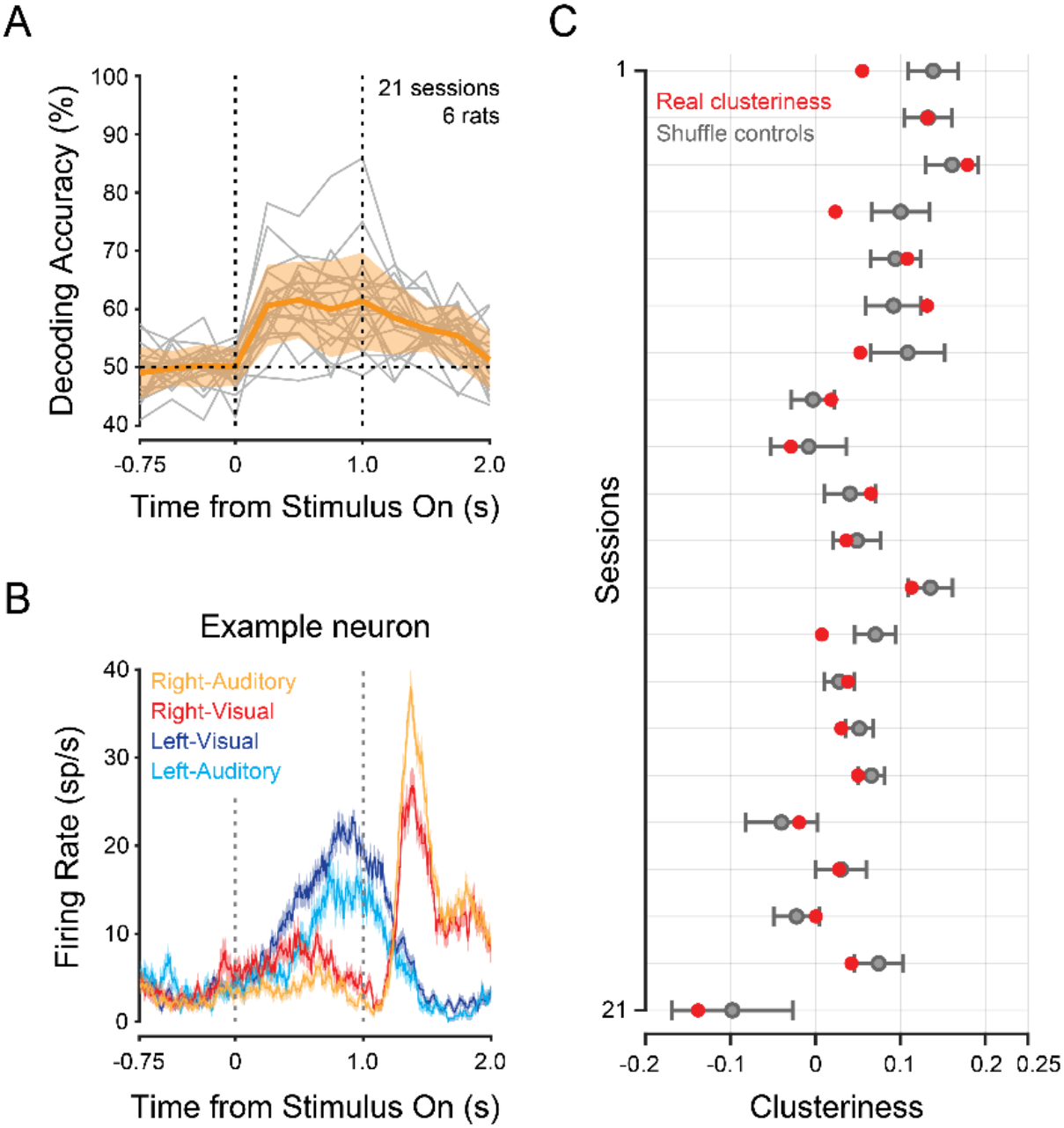
The encoding of stimulus modality and upcoming decision in M2 is category-free. **A)** Accuracy of logistic regression in decoding stimulus modality (visual vs. auditory). Thin grey lines: individual sessions. The orange line: the mean accuracy across 21 sessions. The shade denotes standard deviations. The decoding window was 250 ms long, with no overlap. The number of left- and right-choice trials were balanced within each modality before training. The regression model was 5-fold cross-validated. **B)** The peristimulus time histograms (PSTHs) of an example M2 neuron. Firing rates were calculated using 50-ms bins with a 10-ms step size. Shaded areas denote the standard errors. **C)** The real clusteriness values and their shuffle controls of all 21 sessions. Sessions are shown in the same order as in Figure 3G. Grey error bars denote the standard deviations of 200 shuffles. None of 21 sessions show significant categorical encoding (real clusteriness > shuffle controls, p < 0.05). The real clusteriness values are not significantly higher than the averaged clusteriness of shuffle controls (linear mixed-effects models with rat identity as a random effect, p = 0.097).

Despite using this very conservative test, we observed categorical syllable encoding in M2. 16 out of 21 sessions show significantly higher clusteriness than surrogate controls (Figure 3G). Using the syllable encoding vectors quantified by ePAIRS, we then applied spectral clustering to identify and visualize the neuron clusters (Methods). In the example session, our approach identified 5 clusters, with the neurons within the same cluster showing similar syllable-specific responses, whereas the response differences across clusters were salient (Figure 4A). However, we did not find consistent cluster structures over animals or sessions, which highlighted the variability of syllable encoding (Supp. Fig. 6).

**Figure 6:**
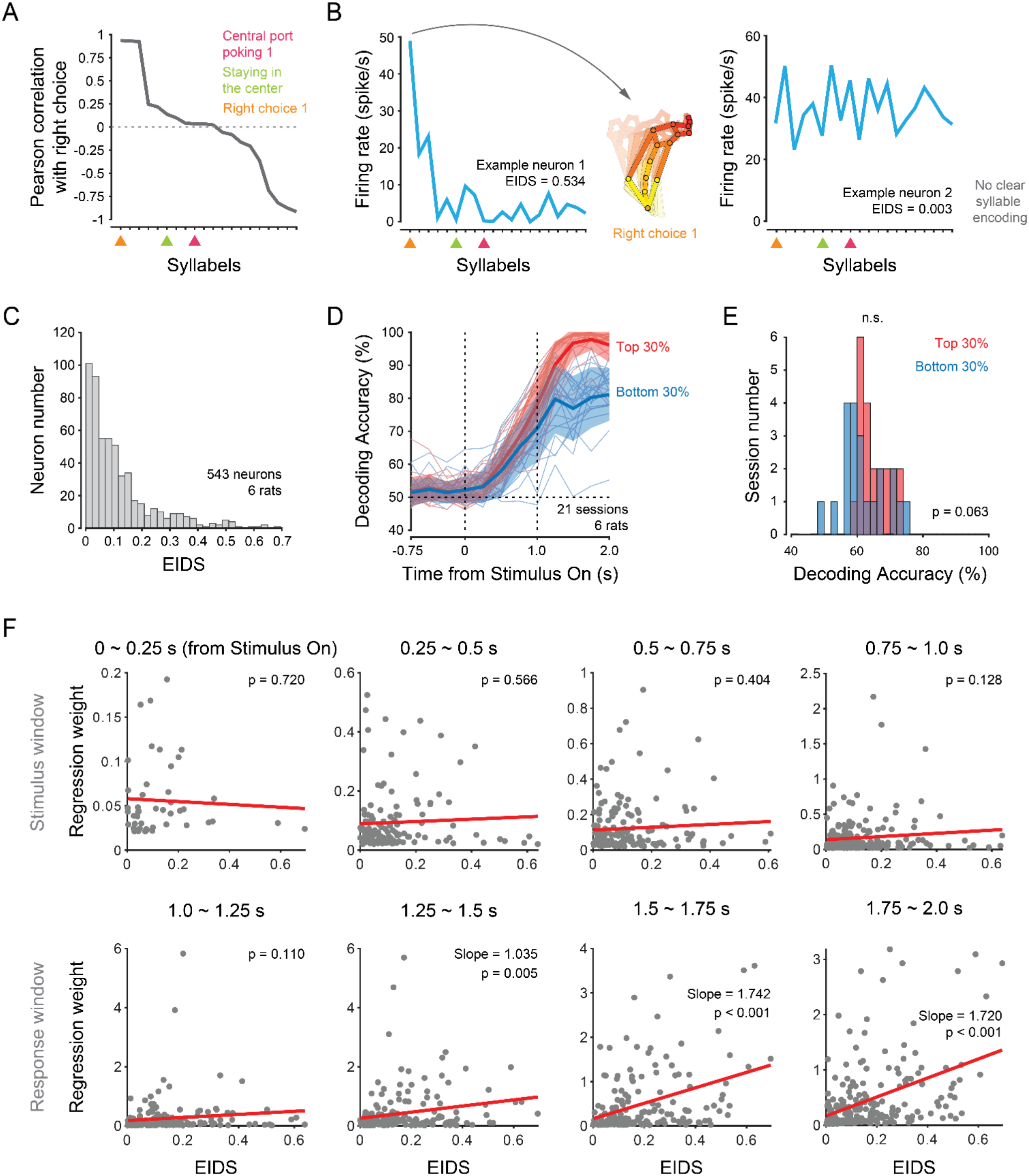
M2 neurons selective for decision-correlated syllables do not encode more decision information. **A)** The correlation coefficients between top 20 syllables and upcoming decisions. The 3 triangles indicate the 3 example syllables in figure 2. Same example session as in figure 2B. **B)** The syllable-specific activity of one high-EIDS (0.534) and one low-EIDS (0.003) neurons. The high-EIDS neuron shows its peak firing rate during syllable “right choice 1”. The low-EIDS neuron shows similar firing rates across multiple syllables without a clear encoding pattern. Syllables are shown on the horizontal axis in the same order as in panel A. **C)** EIDS distribution of M2 neurons. 543 neurons from 6 rats. Due to chronic implantation, the same neurons may be recorded across multiple sessions. We only selected one session randomly from each animal. **D)** Decoding upcoming decisions from the neurons with top 30% or bottom 30% of EIDS values. Thin lines: individual sessions. Thick lines: the mean accuracy across 21 sessions. The shade denotes standard deviations. The decoding window was 250 ms long, with no overlap. The number of left- and right-choice trials were balanced before training. 5-fold cross-validation. **E)** During the stimulus window (0–1.0 s after stimulus onset), the mean accuracy of decoding the upcoming decision did not differ significantly between neurons in the top 30% and those in the bottom 30% of the EIDS distribution (linear mixed-effects models with rat identity as a random effect, difference = 0.032, p = 0.063, 95% confidence interval [−0.003, 0.087]). **F)** The absolute regression weights of neurons in the 8 decoding windows across the stimulus and the response windows. Only the neurons with >0.02 weights were selected. EIDS values and absolute regression weights were positively correlated only after the stimulus window. Each dot denotes one neuron. Same neurons as in panel C.

We next tested which syllables each of the neuron clusters encodes. For each neuron cluster, we employed PCA to reduce the dimensionality of population activity from the number of neurons in the cluster to the first three principal components. We then quantified the population activity associated with each of the top 20 syllables in this 3D space and identified “outliers” as encoded syllables (Methods). For instance, the upper-left cluster in figure 4A encodes three staying-in-the-center and leftwards posture-adjusting syllables (Figure 4B).

Because the syllables were extracted using an unsupervised algorithm, it is possible that the neurons in the same cluster merely encode a single movement that the algorithm divided into multiple syllables. If so, syllables encoded by the same neuron cluster would be highly similar to one another. Syllables encoded by the same neuron cluster were indeed more similar to one another than randomly selected syllables are (Figure 4C, compare blue and red histograms). For comparison, we constructed a control distribution by aggregating the kinematic similarity values for pairs consisting of a syllable encoded by a cluster and its most similar neighbors. This control showed the similarity distribution expected if each cluster encoded only the most kinematically similar syllables. We found that actual similarity values were significantly lower than in the control (Figure 4C, compare red and grey histograms). Therefore, the neuron clusters do not merely encode single movements arbitrarily divided into multiple syllables. Our results suggest that a single categorical neuron cluster may encode multiple distinct movement patterns.

### The encoding of stimulus modality and decision is category-free in M2

Beyond decision and movement signals, rat M2 has also been reported to encode a range of variables^11,13,15^. Here, we used logistic regression to detect the stimulus modality signal in M2 activity (Methods). The decoder could distinguish visual trials from auditory trials upon the stimulus onset moment (Figure 5A). Importantly, individual M2 neurons exhibit “mixed selectivity” for stimulus modality and decision signals^37,38^; the firing rate of a single M2 neuron can be modulated by both modality and decision during the stimulus window (Figure 5B).

Given the categorical encoding of movement syllables, we further tested during stimulus presentation and decision formation whether M2 neurons encode modality and decision in a categorical manner. We grouped trials by stimulus modality and choice (e.g., visual-left and auditory-right) and calculated each neuron’s mean firing rate during stimulus window across trials within each condition using non-overlapping 200-ms bins. ePAIRS was next applied to the z-scored mean activity over conditions (Methods). We shuffled trials randomly across conditions and repeated ePAIRS on the shuffled data 200 times to get control distributions of clusteriness.

None of 21 sessions showed significantly higher clusteriness than surrogate controls, and the real clusteriness values were also not significantly higher than the corresponding shuffle-control means (Figure 5C). This result suggests that although M2 neurons encode movement syllables categorically, their task-conditional activity is category-free.

### During decision formation, choice information in M2 is distributed across neurons irrespective of their syllable tuning

Because rats reported their decisions by poking the left or right port, some syllables would naturally correlate with the upcoming decision (e.g., syllable “right choice 1”; Figure 2G). We therefore asked whether the syllable selectivity of M2 neurons is informative about their selectivity for decision-making parameters. In other words, do neurons that encode the decision-correlated syllables also generally demonstrate high (or low) decision selectivity?

To address this question, we designed a metric “encoding index of decision-correlated syllables” (EIDS; Methods). For each neuron *i*, we first quantified syllable selectivity (*S_i_*) as a 20 × 1 vector in which each entry was the neuron’s mean firing rate during the corresponding top 20 syllable. We then calculated the Pearson correlation coefficient between the occurrence of each syllable and the upcoming decision, which also yields a 20 × 1 vector (*C*). By definition, the syllables strongly correlated with decision-making had non-zero values in vector *C* (Figure 6A). We next subtracted the baseline from each element of *C* to remove the potential baseline bias (*C* − *C̄*). For each neuron *i*, *EIDS_i_* was defined as absolute value of the dot product of *S_i_* and (*C* − *C̄*)., normalized by that neuron’s firing rate (Equation 1).

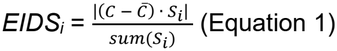

*EIDS_i_* reflected how strong the activity of neuron *i* was driven by decision-correlated syllables. An example neuron that showed its peak activity during syllable “right choice 1” had a high EIDS value (0.534), and another example neuron showed no clear syllable encoding had a low EIDS value (0.003; Figure 6B). The distribution of EIDS values across the neurons from all six rats are plotted in Figure 6C.

We next divided the neurons in each session into groups based on their EIDS values, and decoded upcoming decisions with their firing rates using logistic regression (same method as in Figure 1G). The decoding accuracies of models trained on the neurons with the top 30% and bottom 30% of EIDS values remained similar in the stimulus window during decision formation (Figure 6D, E; Difference = 0.032, p = 0.063, 95% confidence interval [−0.003, 0.087]). To confirm that our finding did not result from poor temporal resolution of decoding, we repeated the same analysis with shorter decoding bins (100 ms). Again, the decoding accuracies were not significantly different (Supp. Fig. 7). This suggests that, during decision formation, the neurons encoding highly decision-correlated syllables encode comparable amounts of decision information as neurons encoding other syllables.

We examined our findings further with another test: studies have reported that some M2 neurons may exhibit their strongest activity before, rather than exactly during, the movement^22–24^. We therefore shifted the firing rate calculation window of syllable-specific activity 200 ms toward the pre-syllable direction, then calculated the syllable-specific activity and repeated the logistic regression decoding. This analysis shows that, between the two groups, a moderate difference in decoding accuracy grows around movement onset, though the overall difference during the stimulus window is weak (Supp. Fig. 8; Difference = 0.049, p < 0.001, 95% confidence interval [0.029, 0.076]).

Finally, we tested whether the EIDS value is associated with each neuron’s contribution to the decoding. Specifically, we trained logistic regression models with LASSO regularization using all M2 neurons, and calculated the Pearson correlation coefficients between EIDS values and regression weights. To erase the effect of firing rate differences on regression weights, the firing rate of each neuron was z-scored before model training. There was no clear relationship between EIDS values and regression weights during the 1-s stimulus window (Figure 6F, top row). In contrast, EIDS values and regression weights were positively correlated during the response window, confirming that our analysis can detect an EIDS-decoding relationship when it exists. (Figure 6F, bottom row).

Taken together, our results show that during decision formation, a neuron’s tuning to decision-correlated syllables predicts its contribution to decision decoding only weakly, if at all. Decision information is therefore distributed across M2 neurons largely independently of their movement tuning. A weak alignment between decision information and movement tuning becomes apparent only as the decision is executed.

## Discussion

We asked how movement and decision signals coexist in M2: whether the two are organized with different representational geometries, and whether an individual neuron’s movement selectivity predicts the decision signals it encodes. Answering this required a description of movement that did not presuppose the task structure, so we used an unsupervised approach to decompose the behavior of rats performing perceptual decisions into sub-second syllables, which proved highly stereotyped, with the 20 most frequent accounting for about 90% of movement during task performance. M2 encoded these syllables categorically, with neurons falling into clusters that shared distinct syllable-specific response patterns. This clustering exceeded that of surrogate populations matched for each neuron’s response values and tuning profile across kinematically similar syllables, indicating that the observed clustering was not simply a consequence of discretizing continuous movements. By contrast, task conditions (modality × decision) in the same recordings were encoded in a category-free manner, suggesting that movement and task variables are represented with different representational geometries. Interestingly, task variables related to the decision were distributed across M2 neurons irrespective of whether the syllables they encoded correlated with the upcoming choice, and remained so until close to the onset of choice execution. Taken together, these results argue that decision signals are idiosyncratically distributed across movement-tuned neuron clusters in M2.

Studies of rat M2 have established this area as a complex one, participating in both motor control and higher cognitive functions. M2 is widely believed to be the region where cognitive processes, such as decision-making, are turned into action outputs^7,8,39^. Our results support and extend this viewpoint: rat M2 neurons encode both upcoming decision and movement syllables while the animal performs a perceptual decision-making task. One possible way to minimize the crosstalk between coexisting decision and movement signals is to process decision signals only in neurons that encode decision-unrelated movements. In this case, fluctuations in decision-correlated activity would not trigger premature actions. However, we found that the encodings of decision and decision-correlated syllables are not segregated. M2 must separate these two signals through other mechanisms.

One potential mechanism is to put decision and syllable signals in orthogonal encoding subspaces^40^. In this case, the two signals can coexist at the single-neuron level, but stay separable at the population level^4,41–43^. Another possibility is that the separation of signals happens in the downstream regions of M2. Recent studies have demonstrated that performing cognitive tasks, such as decision-making, involves a large range of brain regions^19,44–46^. There may not be a “central decision maker” in the brain^47^. A recent study has shown that even medulla, a brainstem structure transferring motor commands from the frontal motor regions to the spinal cord, shares some non-motor dynamics with the motor cortex^48^. It suggests that the separation of motor and cognitive signals may happen at a more fundamental level of the nervous system.

Recent progresses in movement tracking and decomposition have given researchers powerful tools to dissect the temporal dynamics of movement and its relationship with neural activity^31,32,49–51^. Studies have proposed that animal movements may not be organized in a continuous manner. Instead, the movement of freely behaving animals can be decomposed into discrete syllables, which are meaningful and stereotyped. Animals reorganize these syllables depending on the behavioral context^52–56^.

Our study is the first to investigate discrete syllables during perceptual decision-making. All the syllables that we found are whole-body movements, and they are encoded by distinct neuron clusters. This result echoes the idea that the motor neurons in cortex are specified to encode movement modules defined functionally, rather than encoding continuous movement trajectories or individual kinematic variables^57–61^. Indeed, a single cortical motor neuron may project to multiple fundamental motor-control subregions in brainstem and spinal cord, and thereby control multiple muscles^62,63^. Specific stimulations in the motor cortex can trigger complex movements as well^64,65^.

The concepts of categorical and category-free neuron populations were initially introduced to describe the neural geometry of task variable encoding (task context, reward outcome, etc.)^28,38^. Whether high-level frontal regions encode signals in a categorical or category-free way is still under debate^36,66–68^. Here, we applied this analytical framework to the encoding of both movement syllables and task variables. We found clear categories of neurons that are selective for distinct syllable sets during task performance, instead of a smooth variation in movement encoding across neurons. Importantly, syllables were extracted from continuous movement trajectories, unlike the task variables that are discrete by design. Our new shape-preserving surrogate test accounts for the confounding effect of discretizing continuous values in ePAIRS, thereby extending ePAIRS beyond discrete variables to include continuous variables. This extension enables future studies to examine whether continuous variables, such as sensory inputs, are encoded in a categorical or category-free manner.

On the other hand, the encoding of discrete task conditions appears to be category-free, similar to what has been observed in the posterior parietal cortex^28^. The co-existence of categorical and category-free representations of different signals during the same time window uncovers a more detailed neural geometry of M2 activity, and calls for future studies to explore how such a structure emerges and functions at the population level.

## Methods

### Animal information

All surgical and behavioral procedures adhered to the guidelines established by the National Institutes of Health and were approved by the University of California, Los Angeles David Geffen School of Medicine. Behavioral and electrophysiological data was collected from 6 Long-Evans rats (1 female) from Charles River Laboratories (Identifier 006). Sample sizes are similar to previous publications. The animals were under water restriction except during the behavioral sessions and weekends. The light-dark cycle was reversed in the animal room to make the animals active during the behavioral sessions. The light was on from 9 PM to 9 AM every day.

### Perceptual decision-making task

Freely-moving rats were trained to do a 2-alternative auditory/visual decision task based on a task developed previously^26–28^. Experiments took place in dark, sound-proof rigs (Industrial Acoustics, Bronx, NY). The behavior setup is composed of one speaker, one LED board, and three ports with sensors. The behavioral setup is controlled through a Bpod 2.0 system (Sanworks LLC) and customized MATLAB code. Behavioral training started when the rats were 8∼12 weeks old.

Rats were trained to initiate the trial by putting its nose in the central port. After a short random pre-stimulus delay (exponentially distributed, median = 38 ms), the speaker and/or LED board started to play a stimulus sequence (three modalities: sound clicks, white light flashes, or both). In multisensory trials, the sound clicks and LED flashes were synchronized. Trials with different modalities were randomly interleaved. Most of the sessions included all three modalities, with several exceptions containing only visual and auditory trials. The number of stimuli, presented over 1000 ms, ranged from 7 to 17. The decision boundary (12 stimulus) was abstract and learned with experience by the animal. When the number of stimuli was above 12, right choices were rewarded; when the number was below 12, left choices were rewarded (one rat was trained on a flipped version of the task, in which > 12 stimuli were rewarded on the left side). The rewarded sides of the trials with exactly 12 stimuli (10% of trials) were assigned randomly. The duration of the inter-stimulus interval followed a Poisson distribution to ensure the randomness of stimuli.

The stimulus window was followed by a short delay period, the duration of which was randomly drawn from an exponential distribution (median = 96.2 ms). The delay was added to prevent the animals from counting time and ignoring the stimuli in the late stage of the stimulus window. Afterwards, an auditory go cue informed the rat that it was allowed to leave the central port and make the choice. If the rat left the central port before the go cue (i.e., a premature withdrawal), a 2.0 s long white noise punishment would be delivered. The rat poked its nose into the left or right port to report the decision. A water reward or a punishing sound (2.0 s long 15000Hz sharp tone) was next delivered based on whether the decision was correct. To ensure that the rats received enough water and that we collected enough trials, the reward size was set between 18 and 24 µL, depending on body weight. The reward size for each rat was kept consistent across recording sessions.

### Chronic probe implantation, electrophysiological data collection, and spike sorting

We performed chronic Neuropixels 1.0 implantations in the M2 of expert rats to collect electrophysiological data^30^. Surgeries were conducted under 1∼3.5% isoflurane in oxygen anesthesia. After induction of anesthesia, 2 mg/kg meloxicam and 1∼2 mg/kg dexamethasone were injected subcutaneously to further prevent the animal from feeling the pain and reduce inflammation respectively. The skin and tissue covering most parts of the skull were removed. The skin around the skull was retracted laterally and fixed in place with tissue adhesive (Vetbond, 3M). A unilateral craniotomy was performed at +2.2 mm anterior–posterior (AP), ±1.3 mm medio–lateral (ML) to access the brain tissue without causing damage. One Neuropixels 1.0 probe was lowered vertically to a depth of 5∼7 mm at a rate of 0.2∼0.5 mm/min. A drop of DiI was put at the tip of the probe shank to track the implantation trajectory. KWIK-SIL silicone adhesive was applied to the implantation site after the probe reached the target depth to keep the brain tissue alive.

To stabilize the probe over the recording period, each Neuropixels probe was implanted with a 3D-printed holder. Specifically, two types of chronic holders were used: one designed in our lab and one from the Carlos Brody lab at Princeton^69,70^. The holder was secured to the skull with dental cement (C&B Metabond). For grounding, a silver wire connected the probe to a steel grounding screw implanted in the skull above the cerebellum. The grounding screw and Metabond were next covered with Ortho-Jet dental cement. Finally, a 3D-printed cone was placed over the holder and secured with Ortho-Jet dental cement to protect the assembly and support the Neuropixels headstage. Rats were allowed to recover for 4∼7 days following surgery.

This implantation protocol allowed us to stably record single-unit activity over weeks to months, and to retract probes easily. Two of the probes used in this project had been implanted successfully 5 times. Upon retraction, the probes were cleaned with warm Tergazyme solution, DS-2025 Silicone Cleaning Solvent, and deionized water to prepare them for future implantations.

During behavioral sessions, the recording cable was connected to the headstage (attached within the 3D-printed cone) and taped to the cone to minimize movement-related disturbances. SpikeGLX (versions 20201024 / 20230411 / 20250201) was used to collect the electrophysiological data. Spike sorting was accomplished with Kilosort (version 2.5) and manually reviewed with Phy2^71^. Clusters with abnormal waveforms or sharp changes in firing rate within single sessions were removed in the manual check. In total, data from 21 sessions across 6 rats was analyzed (3 left-hemisphere & 3 right-hemisphere implantations). We selected all single units with a firing rate higher than 0.5 spikes/s, and assigned unit regions based on their recording depth and the location of the non-spiking corpus callosum. Each session contained 82.95 (mean) ± 46.14 (standard deviation) single units in M2. The rats were perfused after data collection. The brains were stored in 4% PFA solution, and histological procedures were performed to image the implantation trajectory labeled by DiI.

### Decoding upcoming decision and stimulus modality with logistic regression

For decision decoding, the firing rates of neurons were calculated in non-overlapping 250-ms windows spanning from −0.75 s to 2.0 s relative to the stimulus onset. We trained one regression model for each time window. The numbers of left- and right-choice trials were balanced before training, so the baseline decoding accuracy was 50%. LASSO regularization was applied to reduce overfitting. Model performance was evaluated using outer 5-fold cross-validation, and the LASSO regularization parameter was selected using inner 5-fold cross-validation within each training fold.

For stimulus modality decoding, the same non-overlapping 250-ms windows spanning −0.75 s to 2.0 s relative to stimulus onset were used to calculate neuronal firing rates. A separate logistic regression model was trained for each time window. In addition to balancing the number of visual and auditory trials before model training, we also balanced the number of left- and right-choice trials within each modality group to avoid the potential confounding effects of modality-related choice biases. Decoding performance was evaluated using 5-fold cross-validation. We did not apply LASSO regularization for modality decoding because the regression weights were not used in subsequent analyses.

### Movement tracking

Behavioral videos were recorded with a high-speed camera (FLIR CM3-U3-13Y3M-CS 1/2” Chameleon^®^3 Monochrome) and an open-source software (Labcams, Github link: https://github.com/jcouto/labcams). The camera was mounted on the ceiling of the rig, capturing video at 80 Hz with a resolution of 640 × 512. The light was provided by an infrared lamp to keep the setup dark for the animal. All behavioral and electrophysiological data used in the analyses were collected within the same rig to minimize the confounding effects of physical context and variations in video recording^72^. Video frames, task event markers, and electrophysiological data were aligned with customized MATLAB code.

We employed DeepLabCut (version 3.0.0rc13), a neural-network-based motion tracking software, to track the movement of 19 body parts of the freely-moving rats performing the task^31^. Due to relatively low tracking stability of the tail, the 4 labels placed on the tail were excluded from subsequent analyses. For each rat, a separate DeepLabCut model was trained using 150–250 manually labeled frames as the training dataset. The sample frames were selected from different sessions to make the tracking robust across sessions. After training, we generated labeled videos to test the tracking quality, and kept retraining with new or refined sample frames until the tracking quality was visually acceptable (Supp. Video 1).

### Movement syllables extraction

The movement syllables of rats were extracted with Keypoint-MoSeq (version 0.6.3)^32^, which takes the movement tracking results from DeepLabCut as input. We selected the DeepLabCut tracking results from −2.0 s to 3.0 s relative to stimulus onset, so that the syllables within the −0.5 s to 2.0 s analysis window would not be arbitrarily truncated (Figure 2). The Keypoint-MoSeq model for each rat was trained independently.

Before syllable extraction, Keypoint-MoSeq compressed the movement-tracking data using PCA. We kept at least 90% percent of variance in this step (top 5 or 6 PCs). To estimate the duration range of individual syllables, Keypoint-MoSeq requires a user-specified stickiness hyperparameter. We set this hyperparameter between 5000 and 10000 based on the syllable durations estimated from test runs for each animal. The models were trained until the estimated syllable durations were stable. Across animals, the median durations of all syllables ranged from 250 ms to 400 ms and were robust to the choice of stickiness hyperparameter. The example trajectories in figure 2C are the median trajectories of respective syllables.

### Elliptic projection angle index of response similarity (ePAIRS)

ePAIRS (and its earlier version, projection angle index of response similarity, PAIRS) was developed to detect the existence of clusters in neuronal activity grouped by task variables. Specifically, ePAIRS tests whether there are subpopulations of neurons that share similar encoding properties or whether the encoding of task variables is randomly distributed across all neurons. This method was first reported in a paper published in 2014^28^, and followed by another paper in 2019^36^.

To apply ePAIRS to the neuronal activity of syllables, we calculated the firing rate of each neuron during each individual syllable, and then obtained the averaged firing rates of each neuron for the top 20 syllables. Next, we z-scored the syllable-averaged firing rates of each neuron. Afterwards, we built a matrix with the syllable-averaged firing rates, which had *n* rows by *c* columns, where *n* is the number of neurons and *c* is the number of syllables (20 here). We then applied PCA to the matrix, reducing the dimension number from 20 to 8, which means that each neuron’s syllable-averaged firing rates are represented by a 8-dimensional vector. >85% of variance could be captured by the top 8 dimensions.

Next, for each neuron, we found the angle it made with each of its top *k* nearest neighbors. These *k* values were then averaged for each neuron. This produced a distribution of nearest-neighbor angles, *θ_data_*, with one angle per neuron. The nearest-neighbor number *k* was selected unsupervisedly. We found the smallest value of *k* for which the median of *θ_random_* distribution exceeded π/4 (halfway between 0 and orthogonal, π/2).

We next compared this distribution with a randomly generated control distribution to decide the clusteriness of neuronal encoding of syllables. To get this control distribution, we generated 10,000 simulated data sets composed of *n* random vectors from 8-dimensional Gaussian distribution. Importantly, different dimensions have different scales in the real data after PCA. To simulate this effect, we multiply the simulated data by the singular values of the real data. For each simulated data set, we then computed the distribution of angles, *θ_random_*, using exactly the same method of *k* nearest neighbors. In a dataset where neurons show clusteriness in their encoding properties, the distribution of *θ_data_* values should be significantly lower than the distribution of *θ_random_* values.

To apply ePAIRS to the task-conditional activity (modality × decision) of M2 neurons, we calculated the firing rate of each neuron during the stimulus period using non-overlapping 200-ms windows. We then grouped trials according to stimulus modality and upcoming choice, yielding six groups: three modalities (visual, auditory, and multisensory) × two choices (left and right). The mean firing rate of each neuron was calculated for each group and time window. To minimize the confounding effects of choice bias, only correct trials were included in the calculation of mean firing rates. This generated an *n* × 6 × 5 matrix, where *n* is the number of neurons. We next z-scored the firing rates of each neuron across groups and time windows and used PCA to reduce the dimensionality from 30 (6 × 5) to 8. The PCA output was fed into ePAIRS, and the subsequent steps were identical to those used in the syllable-based ePAIRS analysis. Several sessions included only visual and auditory trials. For these sessions, only four groups were generated.

### Pairwise kinematic similarity between syllables

The similarity in this paper was calculated differently from the similarity dendrogram generated by Keypoint-MoSeq. We first selected syllable events that were at least 100 ms long (8 frames) and temporally normalized all events to 40 frames to make syllables with different durations comparable. Events longer than 40 frames were downsampled, whereas shorter events were extended to 40 frames by interpolation. All syllables were aligned egocentrically based on the centroid and heading direction estimated by Keypoint-MoSeq^32^.

We next extracted the median trajectory of each syllable, and calculated the coordinate differences between each frame and the syllable onset frame. For each pair of syllables, the resulting body-part displacement coordinates were flattened into vectors *a* and *b*. The similarity between *a* and *b* were calculated with equation 2.

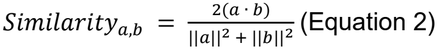

The range of similarity spans from -1 to 1. A value of 1 means that two syllables have exactly the same movement, and -1 means that two syllables are the same in terms of the movement amplitude, but in opposite directions. Framewise similarity was averaged over frames to generate a single similarity value for each pair of syllables.

### Shape-preserving surrogate test for ePAIRS

To test whether the clusteriness of each recording session exceeded that of category-free populations with the same per-neuron response values and the same tuning profile by similarity rank, we generated 200 shape-preserving surrogate populations. For each neuron, we identified its preferred syllable as the syllable eliciting its highest mean activity and independently selected a new preferred syllable uniformly at random. Mean activities were ordered by the similarity of their associated syllables to the original preferred syllable, then reassigned according to similarity rank around the new preference.

For example, if syllables ranked by similarity to the original preference were A–C–B–E–D, with responses 10–3–7–1–2, and the ranking around the newly selected preference D was D–B–E–A–C, those same mean activities were assigned to D–B–E–A–C, respectively. This preserved each neuron’s response values and response profile by similarity rank while randomizing its preferred syllable. Actual and surrogate populations underwent the same per-neuron z-scoring, PCA, and ePAIRS analysis. The one-sided p-value was calculated as the fraction of surrogate clusteriness scores greater than or equal to the actual score.

### Spectral clustering based on ePAIRS results

To detect neuron clusters from ePAIRS angles, we extracted each neuron’s nearest-neighbor indices and angular distances, and then built an adjacency matrix *A*, where each neuron is connected to its *k* nearest neighbors. The angular distance between each pair of neuron vectors was converted into a similarity weight using a Gaussian kernel, so neurons with smaller angles received larger connection weights. Adjacency matrix *A* is symmetric; the connection weights of neurons *i* to *j* and *j* to *i* were the same. Next, we computed the graph Laplacian from adjacency matrix *A* and performed eigen-decomposition. The eigenvalues were sorted to identify an “elbow” or eigen-gap, which can suggest the number of clusters. The cluster number was estimated by finding the largest gap among the early eigenvalues. Finally, k-means clustering was applied to neurons using the cluster number identified by the eigen-decomposition.

We next tested which syllables are members of each neuron cluster. We applied PCA to the z-scored firing rates of each neuron cluster that had more than three neurons, and kept the first 3 PCs. The neural activity associated with the top 20 syllables thus are represented as 20 dot clouds in this PCA space. We represented each syllable cloud by its coordinate-wise median center. We then calculated the Euclidean distances between all pairs of syllable centers (20 × 20) and the median absolute deviation (MAD) of all paired distances (1 value). The distance between each cloud and itself (0 by definition) was removed. For each syllable *i*, we defined *d_i_* as the median Euclidean distance from its center to the centers of the other 19 syllables. In equation 3, we defined the outlier score (*S*) of each syllable *i*.

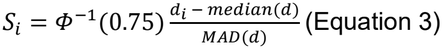

Φ^-1^(0.75) denotes the 75th percentile of a standard normal distribution, which is approximately 0.6745. This scaling factor was selected because, for a Gaussian distribution *X* ∼ *N*(*μ*, *σ*^2^), *median*(|*X* − *μ*|) = *σΦ*^−1^(0.75). For each neuron cluster, syllables with *S_i_* > 5 were classified as encoded syllables.

### Encoding index of decision-correlated syllables (EIDS)

We designed EIDS to quantify how strong a neuron’s activity is driven by movement syllables that are highly correlated with upcoming decisions. First, for each of the top 20 syllables, we classified it as present on a trial if it occupied more than five frames, we then computed the Pearson correlation between this binary presence indicator and the animal’s left or right choice (Figure 6A). Notably, the number of left- and right-choice trials were balanced to avoid biased correlation. Second, for each neuron, we calculated its mean firing rate during each syllable. Third, we centered the 20 syllable–choice correlations by subtracting their mean, and took the dot product of the centered correlation vector and each M2 neuron’s vector of syllable-specific mean firing rates. Finally, we took the absolute value of the dot product and divided it by the sum of that neuron’s 20 syllable-specific mean firing rates to obtain its EIDS.

All these steps are summarized in equation 1, where the syllable–choice correlations are denoted by vector *C*, and the syllable-specific mean firing rates of neuron *i* are denoted by vector *S_i_*.

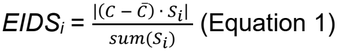

## Data and code availability

The data and code generated in this study will be publicly available upon official publication.

## Author contributions

C.Y. and A.K.C. designed the study. C.Y. and J.C. built the setup and data preprocessing workflow. C.Y. and A.K. collected the data. M.B.R. and M.V. helped with animal handling and data collection. C.Y., A.K.C., and J.F. conducted the analyses. C.Y. and A.K.C. wrote the manuscript with input from all authors.

## Acknowledgements

This work was supported by a Multi-university Research Grant from the Office of Naval Research (AW911NF-16-1-0368). We thank Maxwell D. Melin, Gabriel Rojas-Bowe, Stellina Ao, and Lukas Oesch for their helpful discussions. We also thank Jonathan Kao, Kate Wassum, and Nicholas A. Steinmetz for their scientific feedback while serving on C.Y.’s thesis committee. This work also benefited from the discussions in the 2023 Neural Data Science course at Cold Spring Harbor Laboratory, led by Pascal Wallisch, Mark Reimers, and Michael X. Cohen.

## Supplementary Figures

**Supplementary figure 1:**
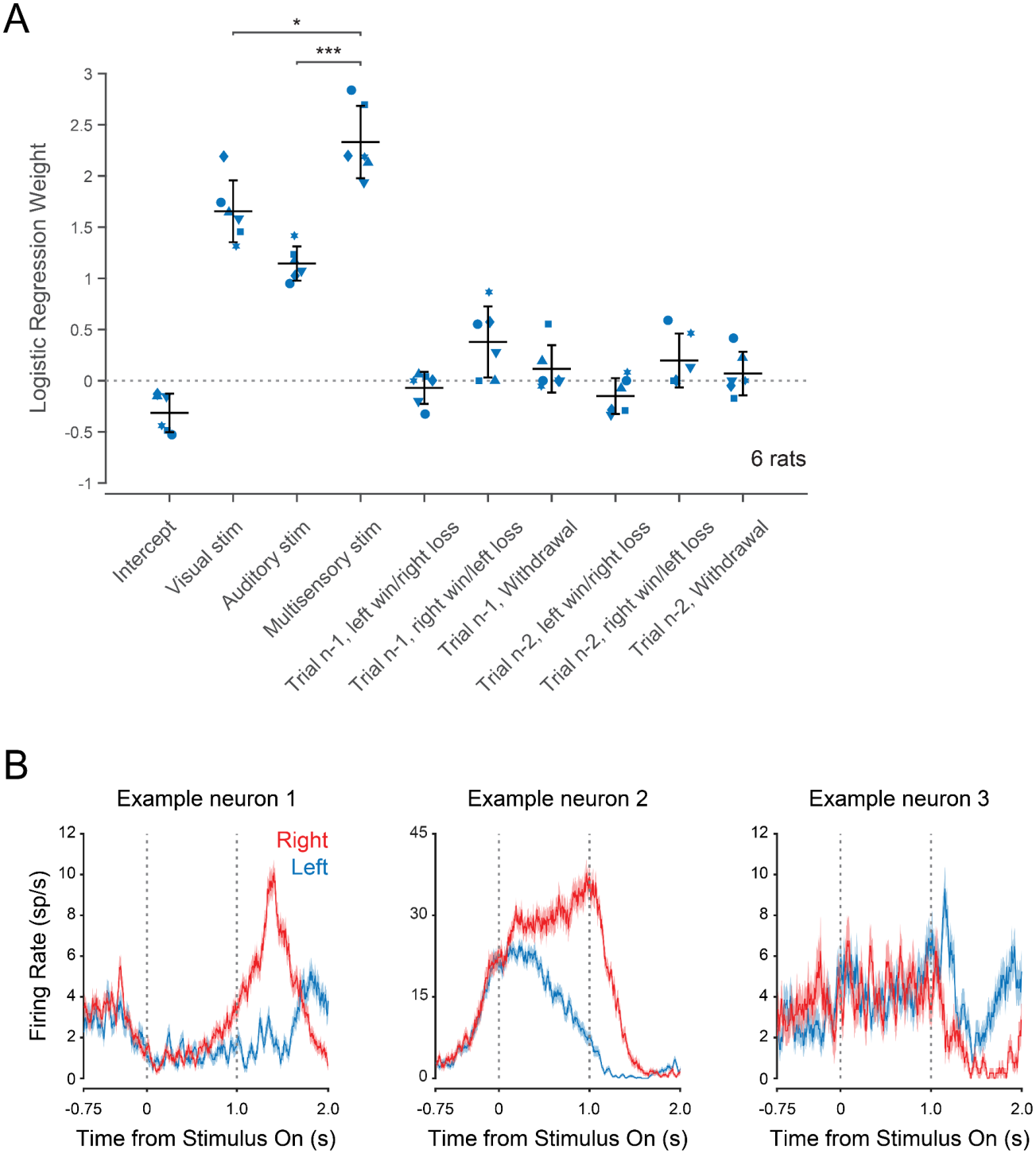
Logistic regression weights & example neuronal activities. **A)** The logistic regression weights of different task variables. Rats made their decisions primarily based on stimulus information though other factors, such as the choice and outcome of the previous trial (trial n-1), also have non-zero weights. The weights of stimulus in multisensory trials are significantly higher than the stimulus weights in unisensory trials, indicating the existence of multisensory enhancement. p (visual stim-multisensory stim, paired t-test) = 0.0174, p (auditory stim-multisensory stim, paired t-test) = 0.0010). Different shapes denote individual rats. **B)** The peristimulus time histograms (PSTHs) of three example M2 neurons. M2 neurons show selectivity for upcoming decisions during the stimulus and/or response windows. Firing rates were calculated using 50-ms bins with a 10-ms step size. Shaded areas denote the standard errors.

**Supplementary figure 2:**
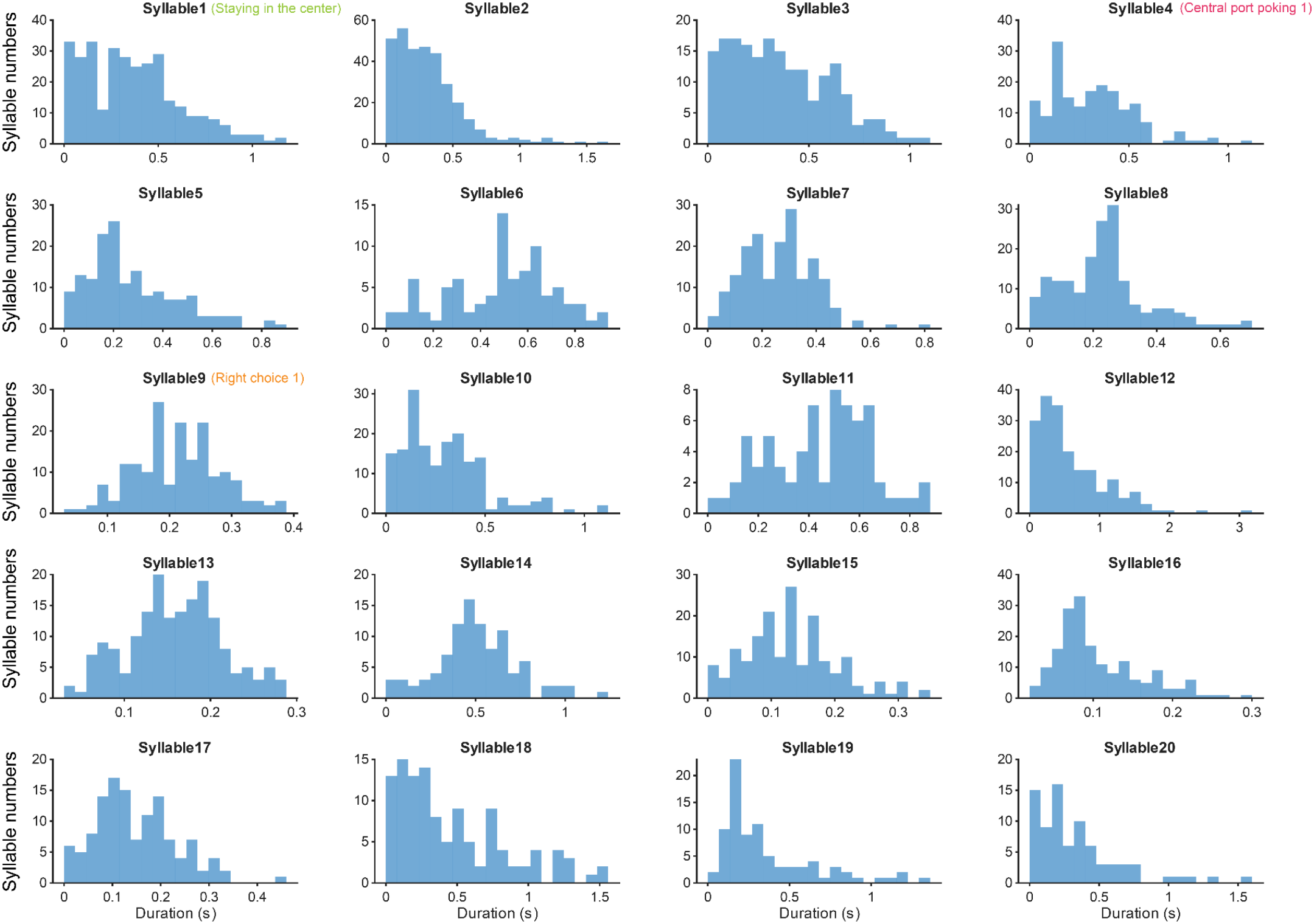
The duration distributions of top 20 syllables, same example session as in figure 2E.

**Supplementary figure 3:**
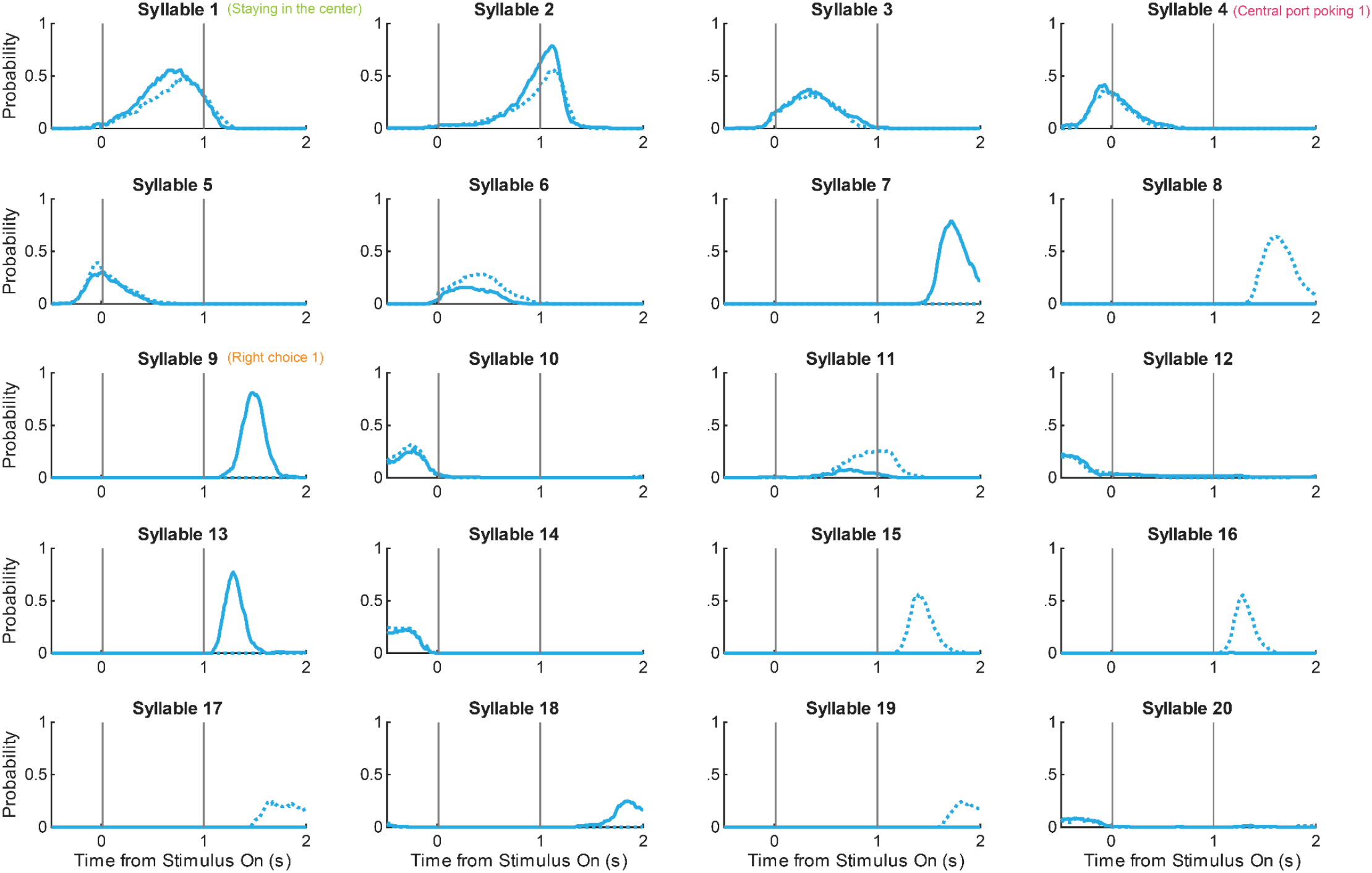
The probability of top 20 syllables over time, same example session as in figure 2G. Solid lines denote right-choice trials, and dashed lines denote left-choice trials.

**Supplementary figure 4:**
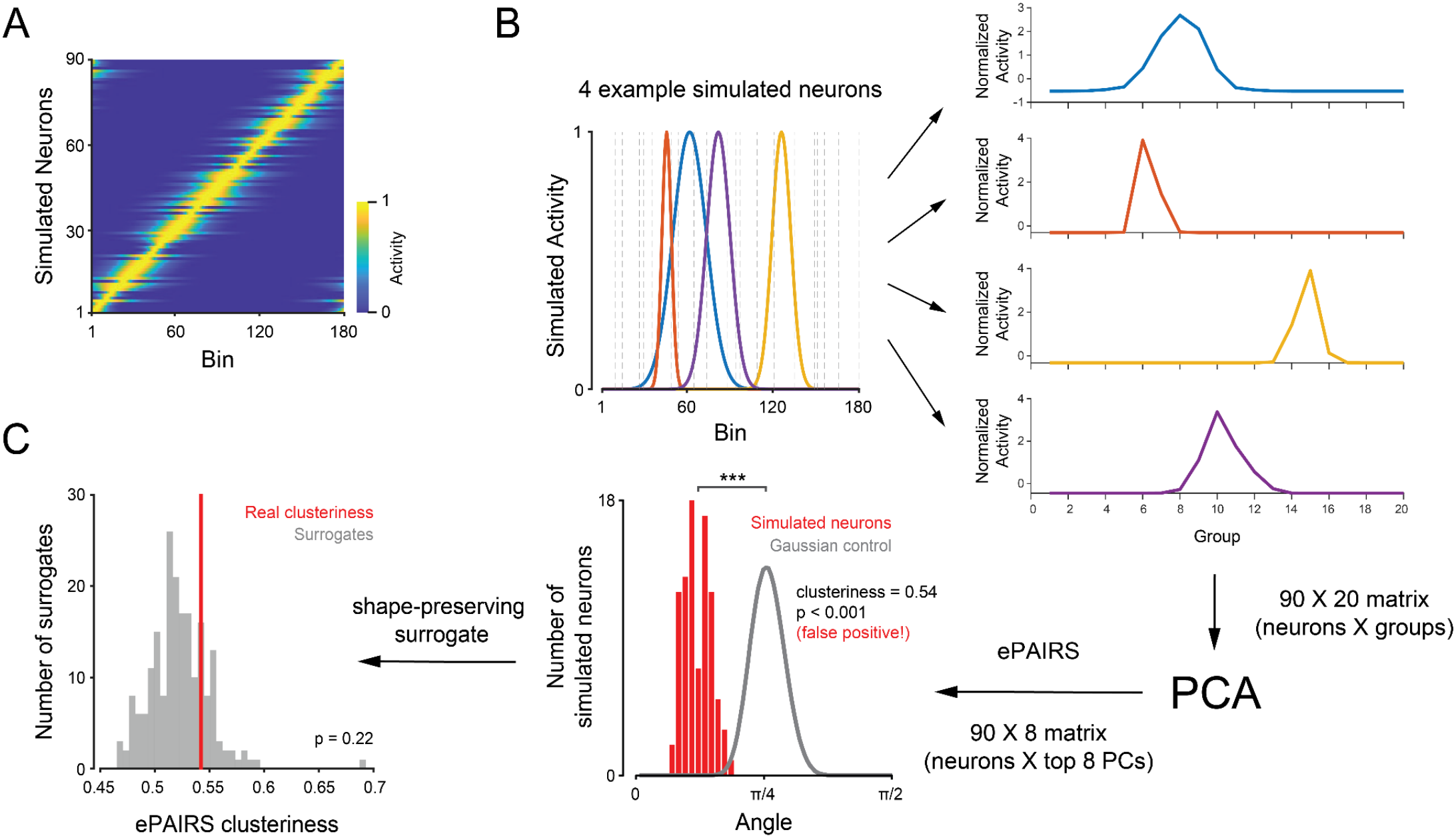
Neuron-grouping may generate spurious clusters, which can be tested by shape-preserving surrogates. **A)** We simulated 90 neurons with Gaussian-shaped tuning curves over 180 circular bins. All activity curves had zero baseline and a peak of 1. Peak locations were evenly spaced at bins 2, 4, …, 180. Each neuron’s tuning width (standard deviation) was independently sampled from a uniform distribution between 3 and 17 bins. **B)** The simulated neurons are randomly divided into 20 consecutive groups (the thin grey dash lines denote the group boundaries) based on their activity profiles. 4 simulated neurons are shown as examples. The widths of groups range randomly from 2 to 15 bins. The grouped activity is normalized (z-score) and then subjected to PCA. The first 8 principal components were used as input to ePAIRS, as in the analysis of the M2 neuronal data. To test the existence of categorical clusters of neurons, ePAIRS compares the distribution of angles between encoding vectors (the red histogram) and a Gaussian control distribution (the grey bell-shaped histogram). A significant difference between these two distributions indicates the existence of clusters (Methods). In our simulation, neurons with uniformly distributed encoding curves generated spurious clusters, which could be erroneously taken as evidence for a categorical representation even in our simulated data that explicitly lacks categories. **C)** We ran the shape-preserving surrogate and ePAIRS 200 times to obtain a control distribution of clusteriness values (Methods). Comparing the real clusteriness in panel B with this control distribution tests whether the original ePAIRS result is false-positive. It is in our simulation.

**Supplementary figure 5:**
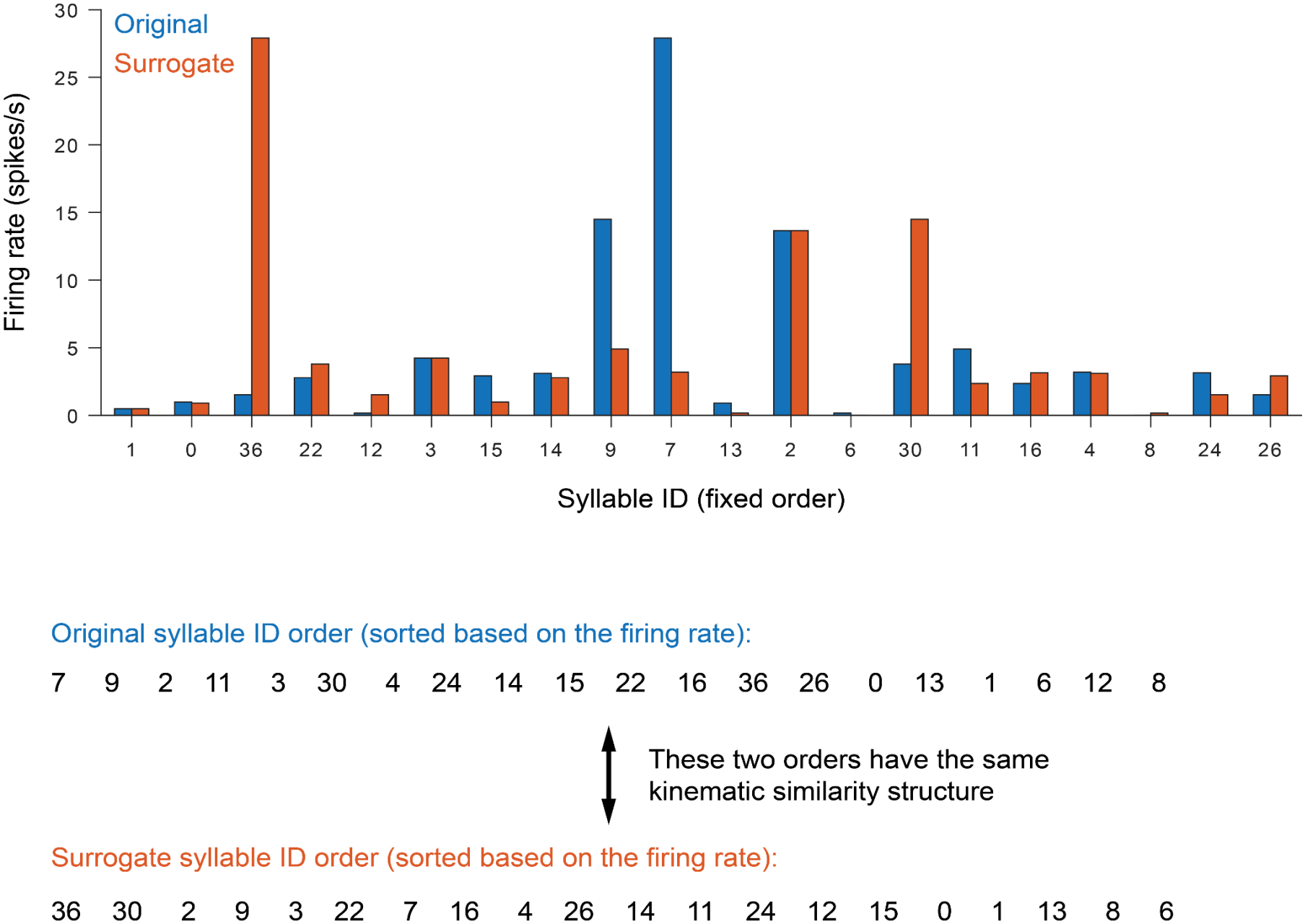
An example surrogate for a single example neuron. **Top:** Mean firing rates for the top 20 syllables before and after surrogate generation. **Bottom:** Syllable IDs ranked by firing rate from highest to lowest for the original neuron and its surrogate. The surrogate preserves the rank order of kinematic similarity to the respective peak syllables. Surrogates are generated independently for each neuron.

**Supplementary figure 6:**
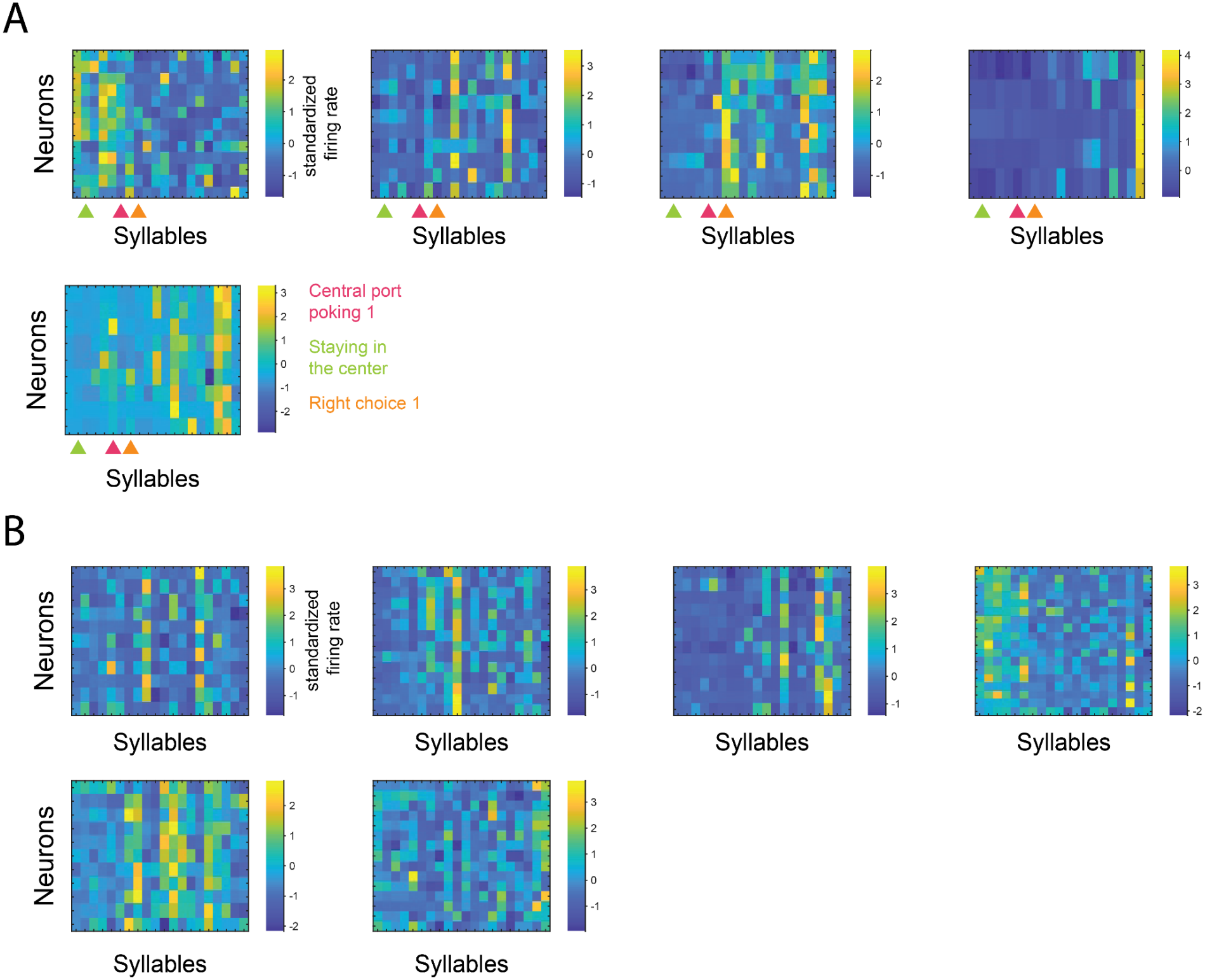
Categorical neuron clusters of syllable encoding in another two example sessions. The clusters found in different sessions or animals can be distinct. **A)** 5 clusters found by spectral clustering in another session from the same example animal as in figure 3E. The 3 triangles indicate the 3 example syllables in figure 2. **B)** 6 clusters found in another example animal (one example session). Keypoint-MoSeq models were trained individually for each animal. Note that each cluster for this session is composed of syllables that have little relationship to those observed in panel A.

**Supplementary figure 7:**
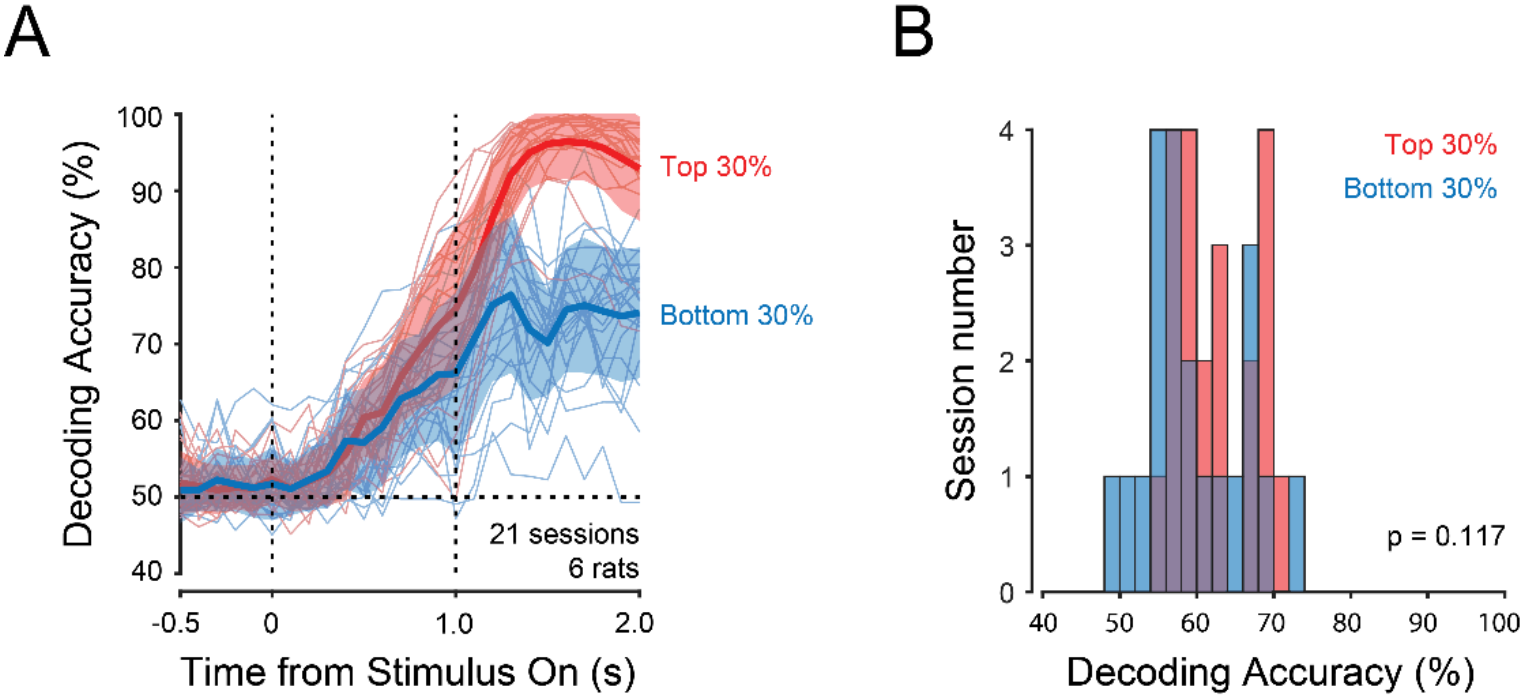
Decoding upcoming decisions from the neurons with top 30% or bottom 30% of EIDS values with non-overlapping 100 ms windows. **A)** Thin lines: individual sessions. Thick lines: the mean accuracy across 21 sessions. The shade denotes standard deviations. The number of left- and right-choice trials were balanced before training. 5-fold cross-validation. **B)** During the 100–1000 ms window after stimulus onset, when mean decoding accuracy exceeded 50%, the mean accuracy of decoding the upcoming decision did not differ significantly between the two groups of neurons (top 30% versus bottom 30% of the EIDS distribution). Linear mixed-effects models with rat identity as a random effect, difference = 0.029, p = 0.117, 95% confidence interval [−0.011, 0.095].

**Supplementary figure 8:**
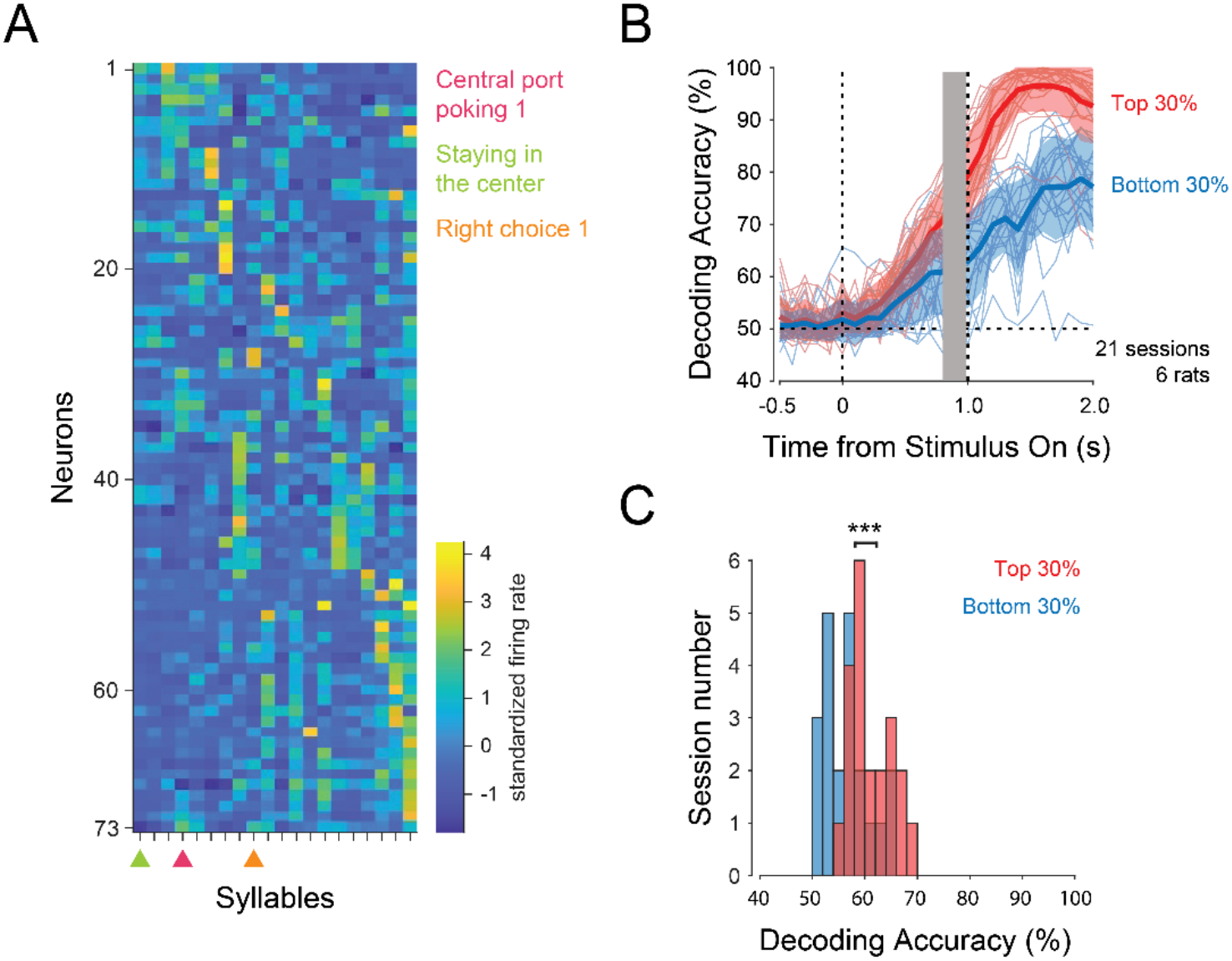
The syllable selectivity and decision decoding with a 200 ms shift toward the pre-syllable direction. **A)** The standardized firing rates of neurons in top 20 syllables. Same example session as in figure 3A. The firing rate calculation window was set 200 ms before the actual movement syllable. The neurons were sorted in the same order as in figure 3A. The 3 triangles at the bottom of the panel indicate the 3 example syllables in figure 2. **B)** Same decoding analysis as in figure 6D, but the EIDS values were calculated with the firing rate window shifted 200 ms toward the pre-syllable direction. The decoding window is 100 ms with no overlap. The last 200 ms in the stimulus window (indicated by the gray box) is unavailable because the time shift moved the activity in the response window to the stimulus window. **C)** After the 200 ms shift, during the 100–800 ms window after stimulus onset, the upcoming decision can be decoded more accurately from the activity of neurons in the top 30% of the EIDS distribution than from the activity of those in the bottom 30% (linear mixed-effects models with rat identity as a random effect, difference = 0.049, p < 0.001, 95% confidence interval [0.029, 0.076]).

